# Distinct ICOS- and OX40-driven CD4⁺ T Cell Programs Shape Divergent B Cell Responses in Rheumatoid Arthritis

**DOI:** 10.64898/2026.12.20.775522

**Authors:** Kazuhiko Higashioka, John M. Sowerby, Lennard Ostendorf, Kathryne E. Marks, Heather L. Roland, Takanori Sasaki, Shani T. Gal Oz, Taehyeung Kim, Anna Helena Jonsson, Elena M. Massarotti, Michael E. Weinblatt, Peter A. Nigrovic, Brian Jones, Ling-Yang Hao, Navin Rao, Kevin S. Wei, Deepak A. Rao

**Author notes:** Correspondence: Deepak Rao MD, PhD, Division of Rheumatology, Inflammation, and Immunity, Brigham and Women’s Hospital, Boston, Massachusetts, USA.

## Abstract

Rheumatoid arthritis (RA) synovium contains activated T cells expressing multiple co-stimulatory receptors, including ICOS and OX40, yet the distinct effects of co-stimulatory pathways on synovial T cells remain incompletely understood. Here, we used functional assays with engineered antigen-presenting cells expressing ICOS ligand (ICOSL) or OX40 ligand (OX40L) to define ICOSL- and OX40L-induced programs in human CD4^+^ T cells. We found that ICOS signaling selectively promotes IL-10 production by CD4^+^ T cells in an Akt-mTORC1-dependent manner. Spatial transcriptomic analyses demonstrated enrichment of both ICOSL and OX40L in T–B interaction niches in RA synovium, and RNA-seq analyses indicate that ICOSL-induced program is upregulated in RA synovial tissue T peripheral helper cells. In vitro, ICOSL-stimulated T cells promote B cell IgG production in an IL-10-dependent manner. Supporting relevance in vivo, a genetic polymorphism that upregulates ICOS expression was associated with higher IL-10 expression in CD4^+^ T cells. In contrast, OX40L induced an inflammatory program characterized by enhanced TNF and IFN-γ production that is upregulated in IFN-response^hi^ CD4^+^ T cells in RA synovium and promotes CD11c⁺CD21⁻ B cell differentiation. These findings reveal that distinct co-stimulatory pathways establish divergent T cell–B cell immune circuits in RA and provide insights into likely effects of the therapeutic targeting of these co-stimulatory pathways.

## Introduction

Rheumatoid arthritis (RA) is a chronic autoimmune disease characterized by persistent synovial inflammation, autoantibody production, and progressive joint destruction (1,2). Multiple lines of genetic, histological, and therapeutic evidence support a central role for CD4⁺ T cells in RA pathogenesis (3–5). Genome-wide association analyses have identified major histocompatibility complex (MHC) class II loci as the strongest genetic risk factors for RA, highlighting the importance of antigen-specific CD4⁺ T-cell responses (6). Furthermore, expanded T-cell receptor (TCR) clones are frequently detected within inflamed synovial tissues (7), suggesting ongoing antigen-driven T-cell activation in the target organ. These observations indicate that interactions between CD4⁺ T cells and antigen-presenting cells contribute substantially to the initiation and perpetuation of synovial inflammation.

Full activation of T cells requires not only antigen recognition through the TCR but also co-stimulatory signals delivered through receptor–ligand interactions (8). These co-stimulatory pathways critically regulate T-cell expansion, survival, differentiation, and effector function, thereby shaping the magnitude and quality of immune responses. Dysregulated co-stimulatory signaling has been implicated in the pathogenesis of multiple autoimmune diseases, and therapeutic modulation of these pathways has emerged as an effective strategy for controlling aberrant immune activation (9). Indeed, blockade of CD28-mediated co-stimulation using CTLA4-Ig has demonstrated substantial clinical efficacy in RA, underscoring the importance of co-stimulatory pathways in disease pathogenesis (5). However, the contribution of many other co-stimulatory receptors to RA immunopathology remains incompletely understood. Among the numerous co-stimulatory pathways implicated in T-cell activation, inducible T-cell co-stimulator (ICOS) and OX40 have emerged as relevant candidates in RA. Both receptors are highly expressed on activated synovial CD4⁺ T cells and have been linked to the regulation of adaptive immune responses (1,10). Studies in murine models of inflammatory arthritis have demonstrated that blockade of ICOS–ICOSL or OX40–OX40L signaling attenuates joint inflammation and suppresses autoimmune responses, supporting a pathogenic role for these pathways (11–14). Despite their recognition as important co-stimulatory pathways, the specific functions of ICOS and OX40 signaling relevant in RA remain incompletely defined. Although both receptors are generally considered co-stimulatory molecules that enhance T-cell activation, accumulating evidence suggests that they may regulate distinct aspects of T-cell biology, including differentiation, survival, cytokine production, and immune regulation (15,16). Clinical studies targeting the ICOS and OX40 pathways have explored the therapeutic potential of modulating these co-stimulatory signals in immune-mediated diseases (17–19). However, whether ICOS and OX40 promote overlapping or divergent transcriptional and functional programs in human CD4⁺ T cells, and how these programs may contribute to inflammatory responses in RA, has not been systematically examined.

In this study, we aimed to define the functional roles of ICOS and OX40 signaling in human RA, with a particular focus on their effects on CD4⁺ T-cell differentiation and function. Specifically, we analyzed ICOSL- and OX40L-induced responses in synovial fluid Tph cells and PD-1^int^CD4⁺ T-cell subsets using bulk RNA-seq and functional studies in vitro. By directly comparing these two co-stimulatory pathways, we identified distinct ICOS- and OX40-driven transcriptional and functional programs that differentially regulate B cell responses relevant in RA. These findings provide a framework for understanding how distinct co-stimulatory pathways may drive divergent adaptive immune responses in RA.

## Results

### Expression of ICOS and OX40 and their ligands in RA synovium

To identify which CD4^+^ T cell populations in RA synovium express ICOS and OX40, we analyzed synovial CD4^+^ T cells in a scRNA-seq dataset of cells from 79 RA synovial tissues samples generated by the AMP RA/SLE Network (Figure 1A)(10). *ICOS* was broadly expressed across synovial CD4⁺ T cell populations, including CXCL13⁺ Tph and Tfh cells (C1 and C4) as well as Treg cells (C3). In contrast, *TNFRSF4*, the gene encoding OX40, was primarily expressed in CXCL13⁺ Tph and Tfh cells and in Treg cells (C1, C3, C4, and C7) (Figure 1B and Supplementary Figure 1A). *CXCL13* and *IL21*, two factors typical of Tfh and Tph cells, were predominantly expressed in clusters C1, C4, and C7, whereas *IL10* expression was specifically enriched in C4. In contrast, the inflammatory cytokine *TNF* was broadly expressed across multiple CD4⁺ T-cell clusters, with the highest expression observed in the IFN-response^hi^ cluster C11 and the cytotoxic cluster C12 (Figure 1C and Supplementary Figure 1A). We next examined surface expression of ICOS and OX40 protein by flow cytometry on RA synovial fluid CD4⁺ T cells, including Tph (PD-1^hi^CXCR5⁻), PD-1^int^CXCR5⁻, and PD-1^-/low^CXCR5⁻ cells (Figure 1D). Consistent with the scRNA-seq findings shown in Figure 1, ICOS was highly expressed by Tph cells but also frequently expressed by PD-1^int^ and somewhat by PD-1^-/low^ CD4⁺ T cells, whereas OX40 expression was markedly enriched in Tph cells (Figure 1E).

**Figure 1.**
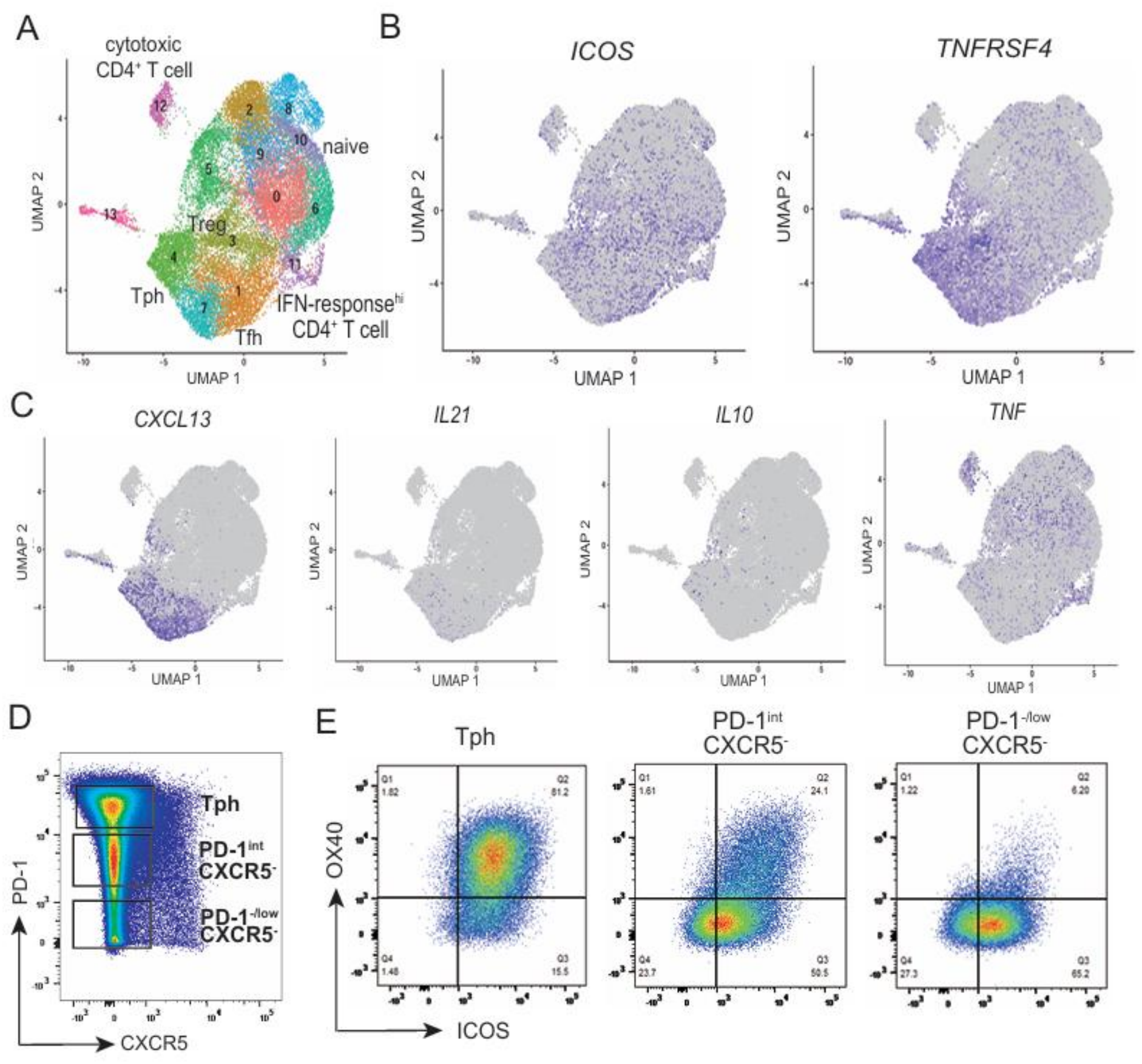
Expression of ICOS/OX40 and their ligands in synovial tissue from patients with RA. **A.** UMAP clustering of scRNA-seq of CD4^+^ T cells from synovial tissue of patients with RA (10). **B.** Expression of *ICOS* and *TNFRSF4* (encoding OX40) in synovial tissue CD4^+^ T cell clusters. **C.** Expression of *CXCL13*, *IL21*, *IL10* and *TNF* in CD4^+^ T cell clusters. **D.** Representative gating plot of PD-1 and CXCR5 on CD4⁺ T cells from seropositive RA synovial fluid. **E.** Expression of ICOS and OX40 on synovial fluid Tph, PD-1^int^CXCR5^-^ and PD-1^-/low^CXCR5^-^ CD4^+^T cell subsets.

We then sought to determine which cell populations express the ligands for ICOS and OX40 by examining their expression across all RA synovial tissue cells in the AMP RA scRNA-seq dataset (Supplementary Figure 1B). ICOS ligand (*ICOSLG*) was primarily expressed by B cells and myeloid cells (Supplementary Figure 1B-D). In contrast, OX40 ligand (*TNFSF4*) was primarily expressed by fibroblasts, B cells, and T cells (Supplementary Figure 1B-D). To assess the spatial distribution of these ligand-expressing cells, we analyzed spatial transcriptomic data from RA synovial tissue (20,21) using a niche-based analysis to identify distinct types of immune niches based on their spatial organization and gene expression (Supplementary Figure 2). Notably ICOS ligand (*ICOSLG*) and OX40 ligand (*TNFSF4*) expression were highest in the T-B interaction niche, highlighting this niche as a potential site of ICOS and OX40 signaling (Figure 2). These findings highlight the high expression of both receptors on Tph cells, as well as expression of the relevant ligands in T-B interaction niches in RA synovium.

**Figure 2.**
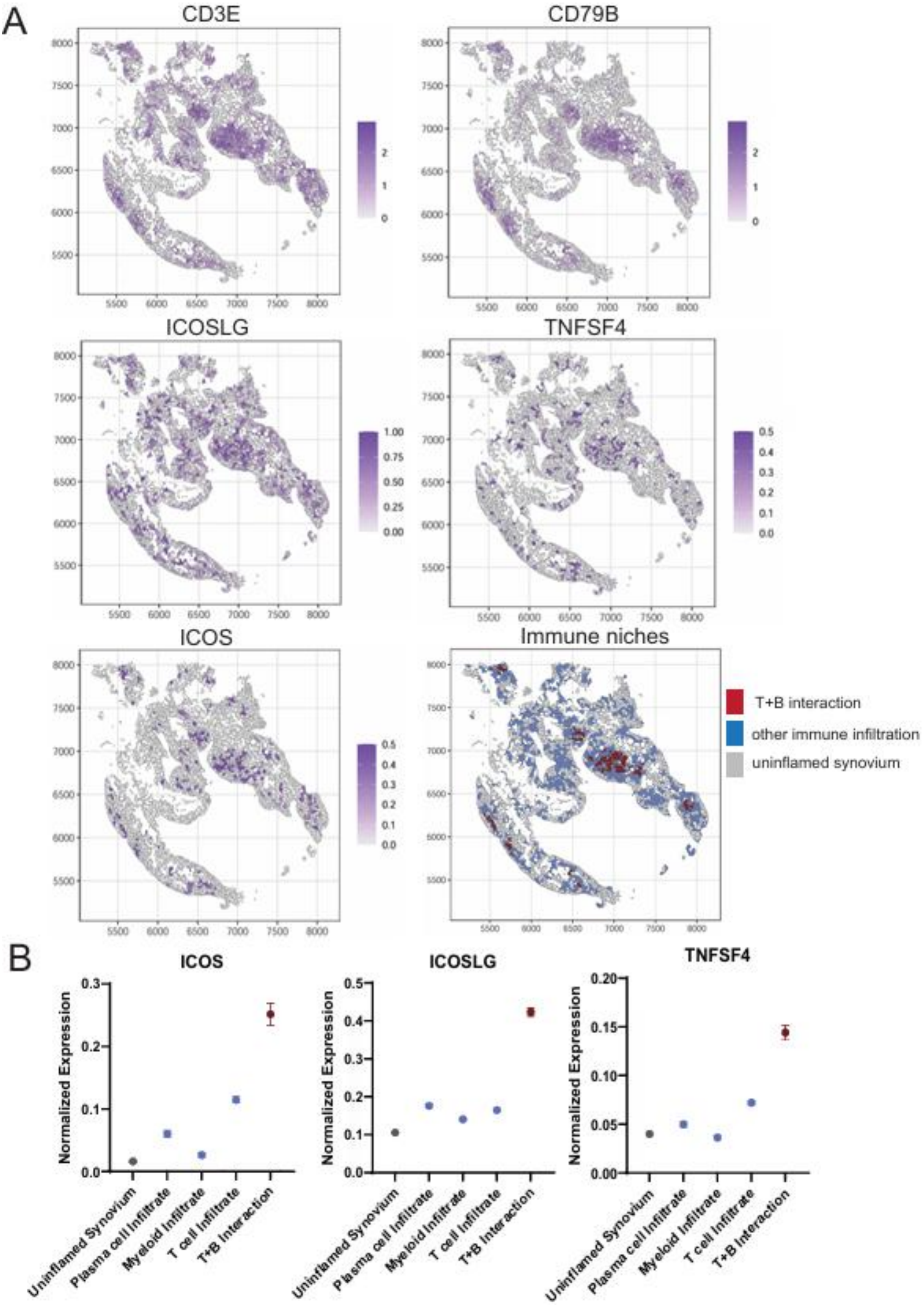
Spatial organization of immune niches and localization of ICOS and OX40 ligand signaling components in RA synovium. **A.** Spatial expression patterns of *CD3E*, *CD79B*, *ICOSLG*, *TNFSF4*, and *ICOS* on the tissue niche level in a representative RA synovial tissue sample. **B.** Quantification of *ICOS*, *ICOSLG*, and *TNFSF4* expression across the different tissue niches using spatial transcriptomic data from 34 synovial tissue samples (paired pre- and posttreatment samples from 17 patients with RA). Data are presented as means with 95% confidence intervals of per-niche gene expression. The numbers of spatial tiles analyzed for each niche type were 65,747 for uninflamed synovium, 4,334 for plasma cell infiltrates, 8,848 for myeloid infiltrates, 12,217 for T cell infiltrates, and 1,649 for T–B interaction niches.

### ICOS and OX40 co-stimulation induce distinct cytokine programs in RA synovial CD4⁺ T cell subsets

To investigate the functional effects of ICOS and OX40 co-stimulation on CD4 T cells from RA joints, we utilized an artificial antigen-presenting cell (APC)–T cell co-culture system. This system employs a murine fibroblast line (L cells) engineered to express CD32 (Fc receptor), CD80 (a ligand for CD28), and CD58 (a ligand for CD2). Anti-CD3 antibody was loaded onto the CD32-expressing L cells, enabling robust and reproducible polyclonal activation of human T cells (Figure 3A). We transduced these L cells to express either ICOSL or OX40L (Figure 3B) and used this system to interrogate the functional and transcriptional programs induced by ICOS and OX40 signaling in RA synovial fluid CD4⁺ T cell subsets.

**Figure 3.**
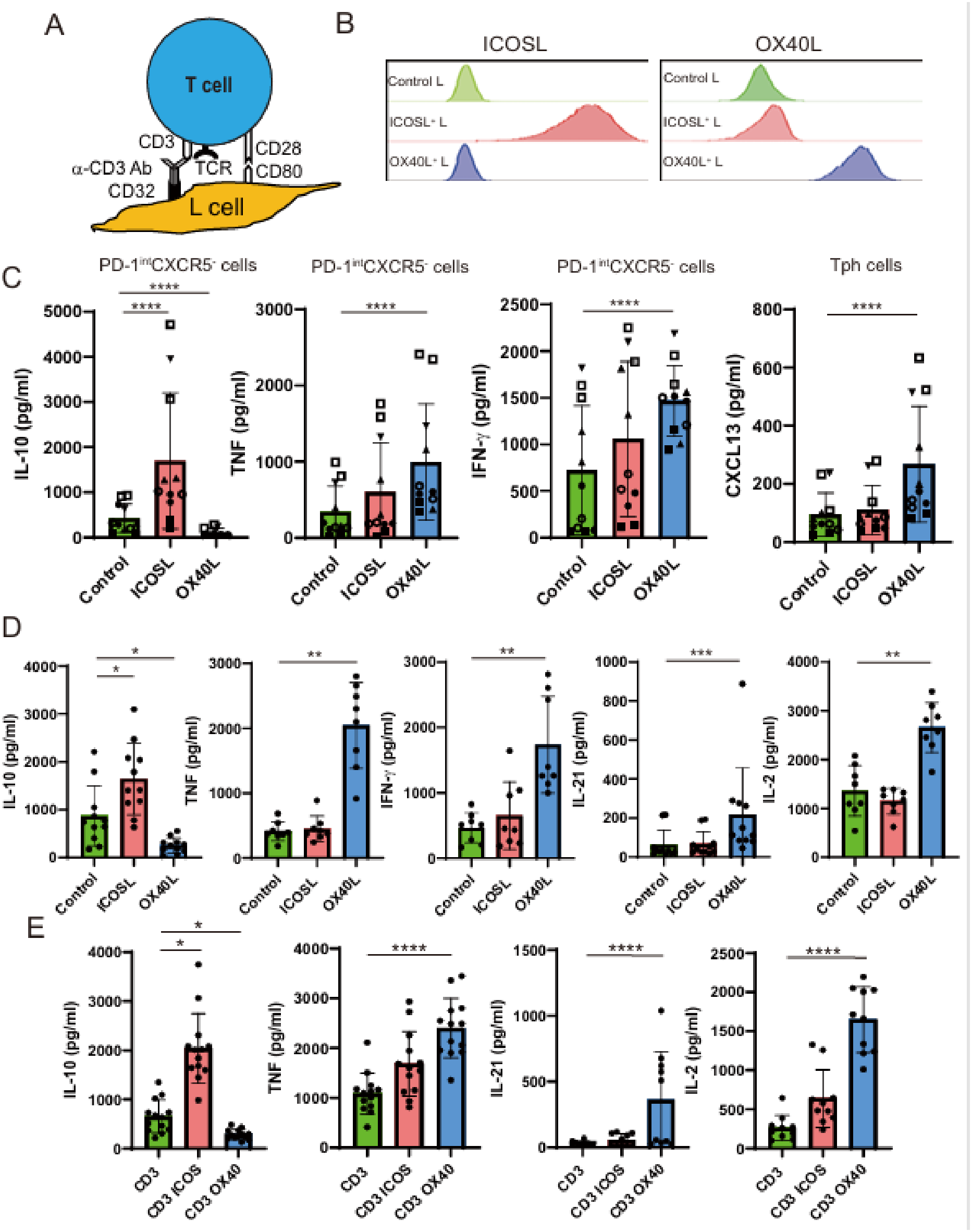
Effects of ligands of ICOS and OX40 on cytokine production by T cell subsets from synovial fluid of patients with RA. **A.** Schematic design of the T cell-L cell co-culture system. **B.** Expression of ICOS ligand and OX40 ligand on control L cells and ligand-expressing L cells assessed by flow cytometry. **C.** Effects of ICOS ligand and OX40 ligand on CXCL13 production by Tph cells and IL-10, TNF and IFN-γ production by PD-1^int^CXCR5^-^ cells measured by ELISA. Five donors were analyzed in duplicate, and one donor was analyzed once (total n = 11 experiments; 6 independent donors). **D.** Effects of ICOS ligand and OX40 ligand on IL-10, TNF, IFN-γ, IL-21 and IL-2 production by memory CD4^+^ T cells from blood measured by ELISA. IL-10 and IL-21 were analyzed in 11 donors, and TNF, IFN-γ and IL-22 were analyzed in 8 donors. **E.** Differential cytokine responses induced by plate-bound ICOSL and OX40L stimulation by memory CD4⁺ T cells from blood. IL-10 and TNF were analyzed in 13 donors, and IL-2 and IL-21 were analyzed in 10 donors. ICOSL-Fc, OX40L-His trimer, or IgG1 Fc control proteins were plate-bound at equivalent concentrations. *=*P* < 0.05, **=*P* <0.01, ***=*P* <0.01 and ****=*P* < 0.0001. Statistical analysis was performed using linear mixed-effects models with donor as a random effect and Dunnett’s multiple comparisons test for **C**, and the Friedman test followed by Dunn’s multiple comparisons test for **D** and **E**.

We investigated the effects of ICOS and OX40 co-stimulation on cytokine production by Tph cells, which provide help to B cells, and by PD-1^int^CXCR5^-^ CD4 T cells, which are enriched in other activated cell phenotypes. In Tph cells, OX40L stimulation enhanced CXCL13 production, while ICOS stimulation did not (Figure 3C). Compared with PD-1^int^CXCR5^-^CD4^+^ T cells, ex vivo Tph cells expressed substantially lower levels of IFN-γ, TNF, and IL-10, making it difficult to reliably quantify co-stimulation-induced changes in these cytokines. In contrast, in PD-1^int^CXCR5⁻ CD4⁺ T cells, ICOSL stimulation preferentially promoted IL-10 production, whereas OX40L stimulation induced pro-inflammatory cytokines, including IFN-γ and TNF, while suppressing IL-10 production (Figure 3C). Similar cytokine patterns were also observed in blood memory CD4⁺ T cells, with ICOSL promoting IL-10 production and OX40L enhancing IFN-γ and TNF production while suppressing IL-10 production, consistent with the findings in synovial fluid PD-1^int^CXCR5⁻CD4⁺ T cells. OX40L stimulation also induced IL-21 and IL-2 production in blood memory CD4⁺ T cells (Figure 3D). Consistent with the L cell-based stimulation system, Fc-tagged plate-bound ICOSL and OX40L stimulation elicited distinct cytokine programs, with ICOSL promoting IL-10 production and OX40L enhancing TNF, IL-2, and IL-21 production while suppressing IL-10 production (Figure 3E). Collectively, these findings demonstrate that ICOS and OX40 co-stimulation induce distinct functional programs across human CD4⁺ T cell subsets.

### ICOS and OX40 define divergent transcriptional and gene expression programs in RA synovial CD4⁺ T cells

To further define ICOS- and OX40-driven transcriptional programs in RA synovial CD4⁺ T cells, we performed bulk RNA-seq analysis of sorted synovial fluid Tph cells stimulated with ICOSL-, OX40L-, or control L cells. Principal component analysis revealed a clear separation of the three conditions, with ICOSL- and OX40L-stimulated cells diverging along both PC1 and PC2 axes, while control-stimulated cells formed a distinct central cluster, indicating divergent transcriptional reprogramming induced by ICOS and OX40 signaling (Figure 4A). Differential expression analysis revealed distinct sets of genes upregulated by ICOSL and OX40L stimulation (Figure 4B). To assess the expression of these distinct transcriptional programs by T cells that infiltrate synovial tissue, ICOS- and OX40-induced differentially expressed genes were used to generate gene signature modules, and corresponding module scores were calculated and mapped onto the RA synovial tissue T cell scRNA-seq dataset (Figure 1) to determine their enrichment across T cell subsets. The ICOS signature was significantly enriched in cluster 4 Tph cells, whereas the OX40 signature was preferentially enriched in cluster 11 IFN-response^hi^ CD4⁺ T cells (Figure 4C). Notably, stimulation of synovial fluid PD-1^int^CXCR5⁻ CD4⁺ T cells with ICOSL- versus OX40L L cells induced gene profiles that substantially overlapped with those induced in in vitro stimulated Tph cells (Supplementary Figure 3A–C), and both Tph and PD-1^int^CXCR5^-^ T cell-derived signatures exhibited similar enrichment patterns when mapped onto the RA synovial tissue T cell scRNA-seq dataset (Supplementary Figure 3D compared to Figure 4C).

**Figure 4.**
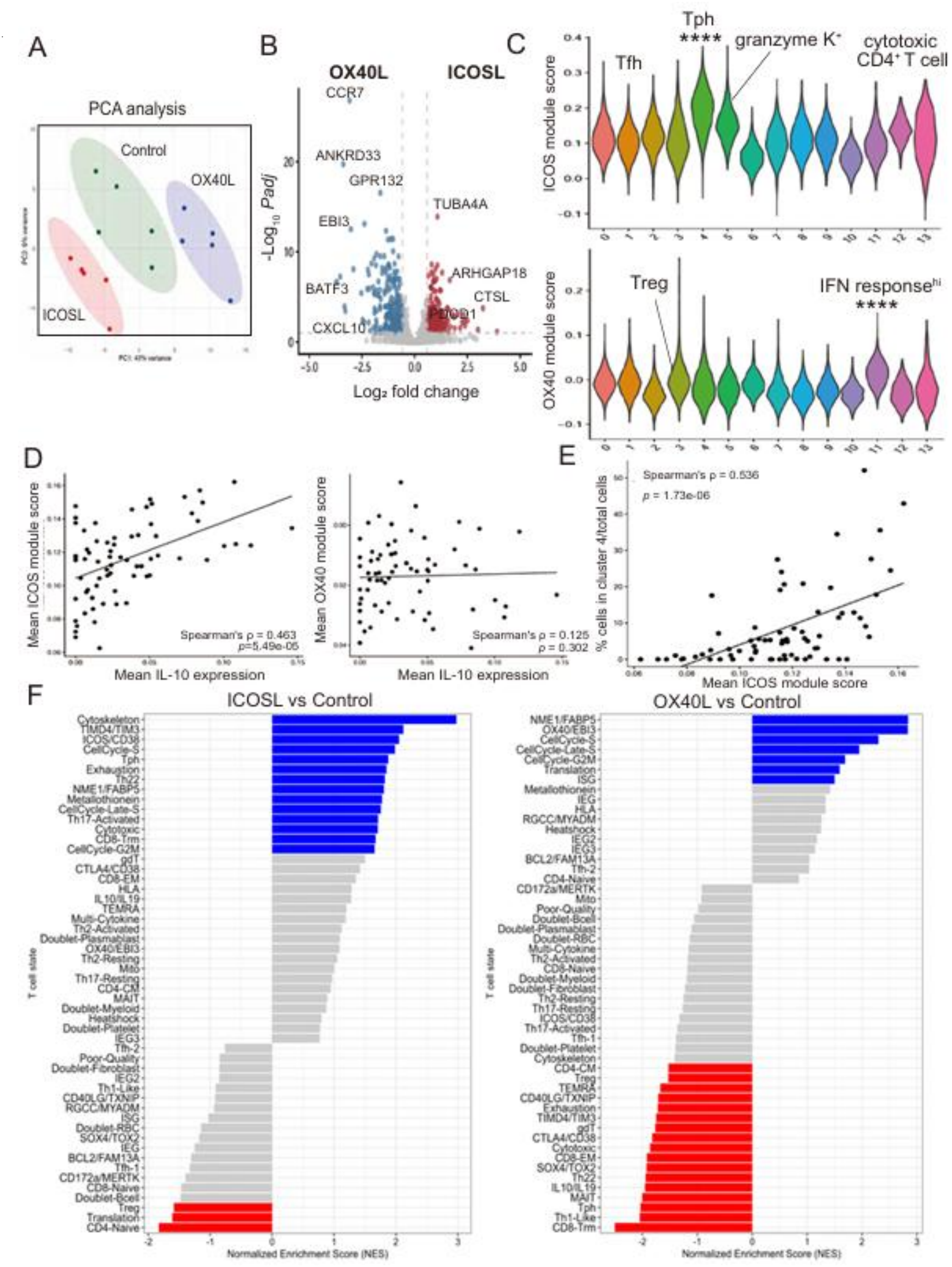
ICOS and OX40 induce divergent transcriptional programs in RA synovial fluid CD4⁺ T cells. **A.** PCA of bulk RNA-seq data from sorted RA synovial fluid Tph cells stimulated with ICOSL-expressing, OX40L-expressing, or control L cells. **B.** Differentially expressed genes (DEGs) induced by ICOSL or OX40L stimulation in RA synovial fluid Tph cells. **C.** Module scores of ICOS- and OX40-induced gene signatures, generated from DEGs identified in (B), were calculated and compared across RA synovial tissue CD4⁺ T cell subsets using the synovial scRNA-seq dataset (10). **D and E.** Correlation analysis between ICOS or OX40 module scores and *IL10* expression (D) and correlation analysis between ICOS module score and the proportion of cluster 4 in RA synovium (E) across individual RA synovial CD4⁺ T cell samples. Spearman correlation coefficients (ρ) and P values are shown **F.** TCAT analysis of bulk RNA-seq data from RA synovial Tph cells stimulated with ICOSL- or OX40L-expressing L cells. Enrichment of T cell functional gene expression programs following ICOSL versus control stimulation (left) and OX40L versus control stimulation (right). ****=*P* < 0.0001. Kruskal–Wallis test followed by pairwise Wilcoxon rank-sum tests with Benjamini–Hochberg correction.

To determine whether ICOS- and OX40-associated transcriptional programs were linked to cytokine expression by synovial tissue T cells across patients, we calculated mean ICOS-induced and OX40-induced module scores for total synovial tissue CD4^+^ T cells from each individual patient, as well as mean expression of key cytokines, and assessed their correlations. Across individual patients, CD4 T cell expression of the ICOS module score showed a significant positive correlation with IL-10 expression (ρ = 0.46, p = 5.5 × 10^-5^), whereas no significant correlation was observed between the OX40 module score and IL-10 expression (ρ = 0.125, p = 0.30) (Figure 4D).

In addition, the proportion of cluster 4 Tph cells within synovial CD4⁺ T cells correlated positively with the ICOS module score (ρ = 0.54, p = 1.7 × 10^-6^) (Figure 4E). Consistent with these findings, analysis of Tph-associated cytokines demonstrated that the ICOS module score correlated positively with *IL21* and *CXCL13* expression (IL-21:ρ = 0.28, p = 0.018; CXCL13: ρ = 0.27, p = 0.025), whereas the OX40 module score showed no correlation with either gene (*IL21*:ρ = 0.22, p = 0.065; *CXCL13*: ρ = 0.17, p = 0.16) (Supplementary Figure 4). To further contextualize these findings at the level of coordinated T cell gene expression programs, we applied the T-CellAnnoTator (TCAT) framework, which defined gene expression programs for diverse T cell functional states (22).

Using TCAT-derived gene sets, ICOSL stimulation was associated with enrichment of both ICOS/CD38 and Tph-related gene sets, whereas OX40L stimulation induced enrichment of OX40/EBI3-associated programs as well as cell cycle–related gene sets (Figure 4F). Notably, IL10/IL19- and Tph-related gene sets were reduced by OX40L stimulation, despite increased CXCL13 production by ELISA (Figure 3C). Collectively, these data demonstrate that ICOS and OX40 signaling programs induce divergent transcriptional states associated with distinct RA synovial CD4⁺ T cell populations.

### ICOSL-induced IL-10 production is dependent on Akt–mTORC1 signaling in human CD4⁺ T cells

To elucidate the mechanism underlying ICOSL-induced IL-10 production, we next focused on the ICOS–Akt–mTOR signaling axis. ICOS signaling is known to activate the PI3K–Akt pathway (23), which functions as a major upstream regulator of mTORC1 signaling (24), and previous studies in macrophages have implicated PI3K–Akt signaling in the regulation of IL-10 production (25,26). To test whether Akt–mTORC1 pathway mediates ICOSL-induced IL-10 production in human T cells, we stimulated blood memory CD4⁺ T cells in the presence or absence of pharmacologic inhibition of Akt or mTORC1 (rapamycin) and assessed intracellular cytokine production by flow cytometry. Both Akt inhibition and rapamycin treatment significantly suppressed ICOSL-induced IL-10 production (Figure 5A). Under these conditions, IL-10 production was reduced to levels comparable to control-stimulated cells, indicating that blockade of Akt–mTORC1 signaling abrogates the enhancing effect of ICOSL on IL-10 production. In contrast, neither Akt inhibition nor mTORC1 inhibition significantly affected TNF production.

**Figure 5.**
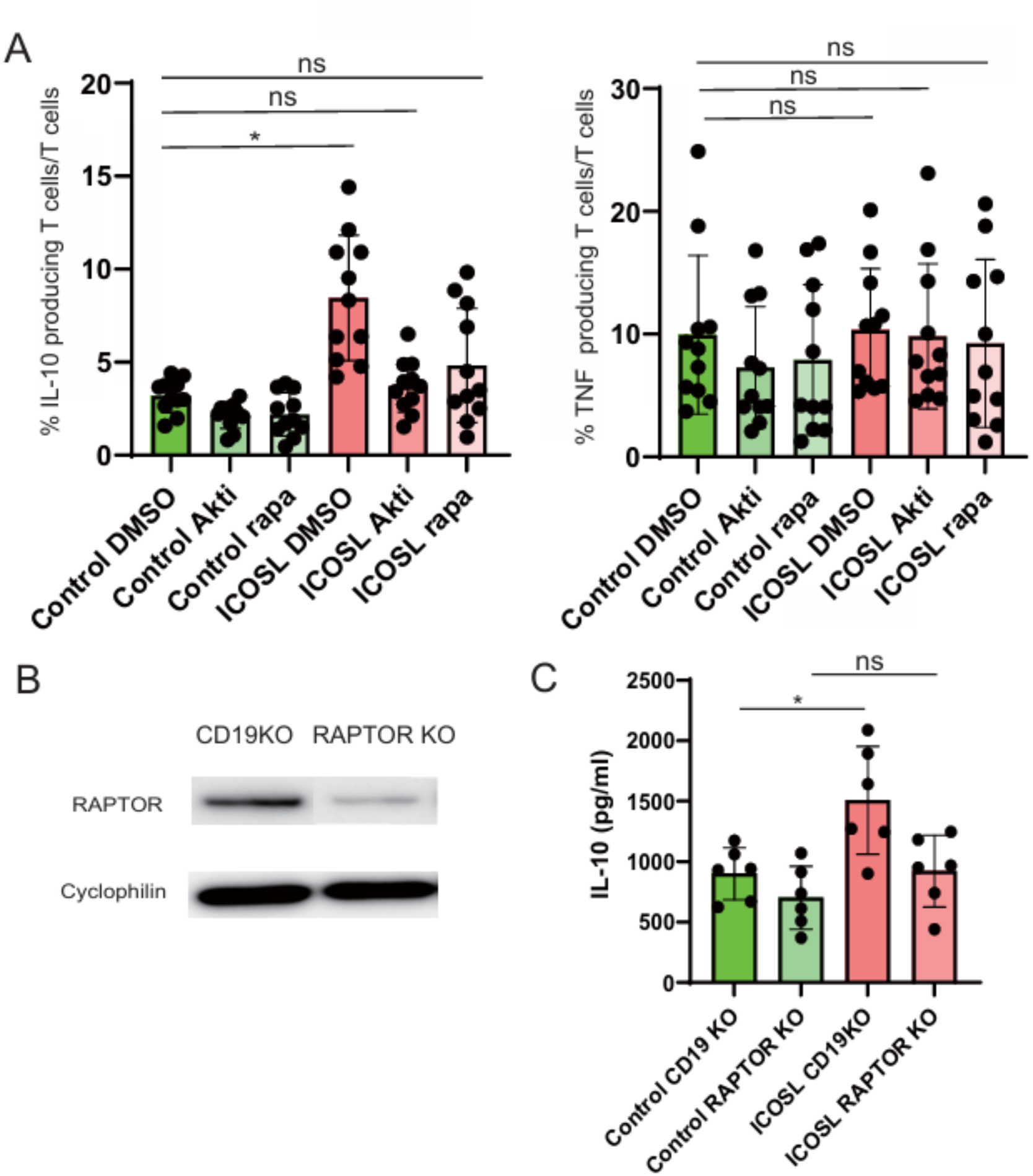
Akt–mTORC1 signaling is required for ICOSL-induced IL-10 production in human CD4⁺ T cells. **A.** Memory CD4⁺ T cells from blood were stimulated with control or ICOSL-expressing L cells in the presence or absence of an Akt inhibitor (Akti, 1 *`μ`* M) or rapamycin (rapa, 1nM) for 2 days. IL-10 (left) and TNF (right) production was analyzed by intracellular flow cytometry. **B.** Western blot validation of RAPTOR knockout in memory CD4⁺ T cells following CRISPR-mediated gene editing. **C.** CD19-knockout (KO) and RAPTOR-KO memory CD4⁺ T cells were cultured with control or ICOSL^+^ L cells for 2 days and IL-10 production was assessed by ELISA (N=6). *=*P* < 0.05; NS=not significant. Friedman test followed by Dunn’s multiple comparisons test.

To further validate the requirement for mTORC1 signaling, we genetically disrupted this pathway by CRISPR-mediated deletion of RAPTOR, a core component of the mTORC1 complex. Successful knockout of RAPTOR was confirmed by Western blot prior to functional analysis (Figure 5B). Consistent with the pharmacologic inhibition experiments, ICOSL significantly increased IL-10 production in CD19-knockout (KO) T cells, whereas this induction was abolished in RAPTOR-KO T cells, indicating that ICOSL-induced IL-10 production is mediated through mTORC1 signaling (Figure 5C). Together, these results demonstrate that ICOSL-driven IL-10 production in human CD4⁺ T cells is dependent on the Akt–mTORC1 signaling pathway.

### The RA risk allele rs117701653 enhances ICOS-dependent IL-10 production in human memory CD4⁺ T cells

To assess whether evidence of ICOS-induced IL-10 can be seen in vivo in humans, we leveraged prior observations from fine-mapping and functional studies that identified rs117701653 as a non-coding single nucleotide polymorphism within the CD28/CTLA4/ICOS locus that is associated with risk of RA (27,28) and leads to upregulation of ICOS expression in individuals carrying the risk allele (29). Consistent with the previously reported increase in ICOS expression, ICOSL stimulation induced stronger downstream signaling, including enhanced Akt phosphorylation, in memory CD4⁺ T cells from individuals carrying the AA (risk) genotype compared with CC carriers (29). To examine the potential effects of this variant on IL-10 expression, we isolated blood memory CD4⁺ T cells from control donors stratified by genotype (AA, n = 16; CC, n = 11) and stimulated them with L cells expressing ICOSL, OX40L, or control ligands, followed by assessment of IL-10 and TNF production by intracellular staining (Figure 6A). Under control or OX40L stimulation conditions, IL-10 production was comparable between AA and CC genotype carriers. In contrast, ICOSL stimulation selectively enhanced IL-10 production in memory CD4⁺ T cells from AA carriers compared with CC carriers (Figure 6B). Notably, TNF production was not significantly different between genotypes under any stimulation condition (Figure 6B), indicating a selective effect on IL-10 induction. Together, these results demonstrate that the rs117701653 risk allele enhances ICOS-dependent IL-10 production in human memory CD4⁺ T cells, consistent with increased ICOS signaling capacity associated with this variant.

**Figure 6.**
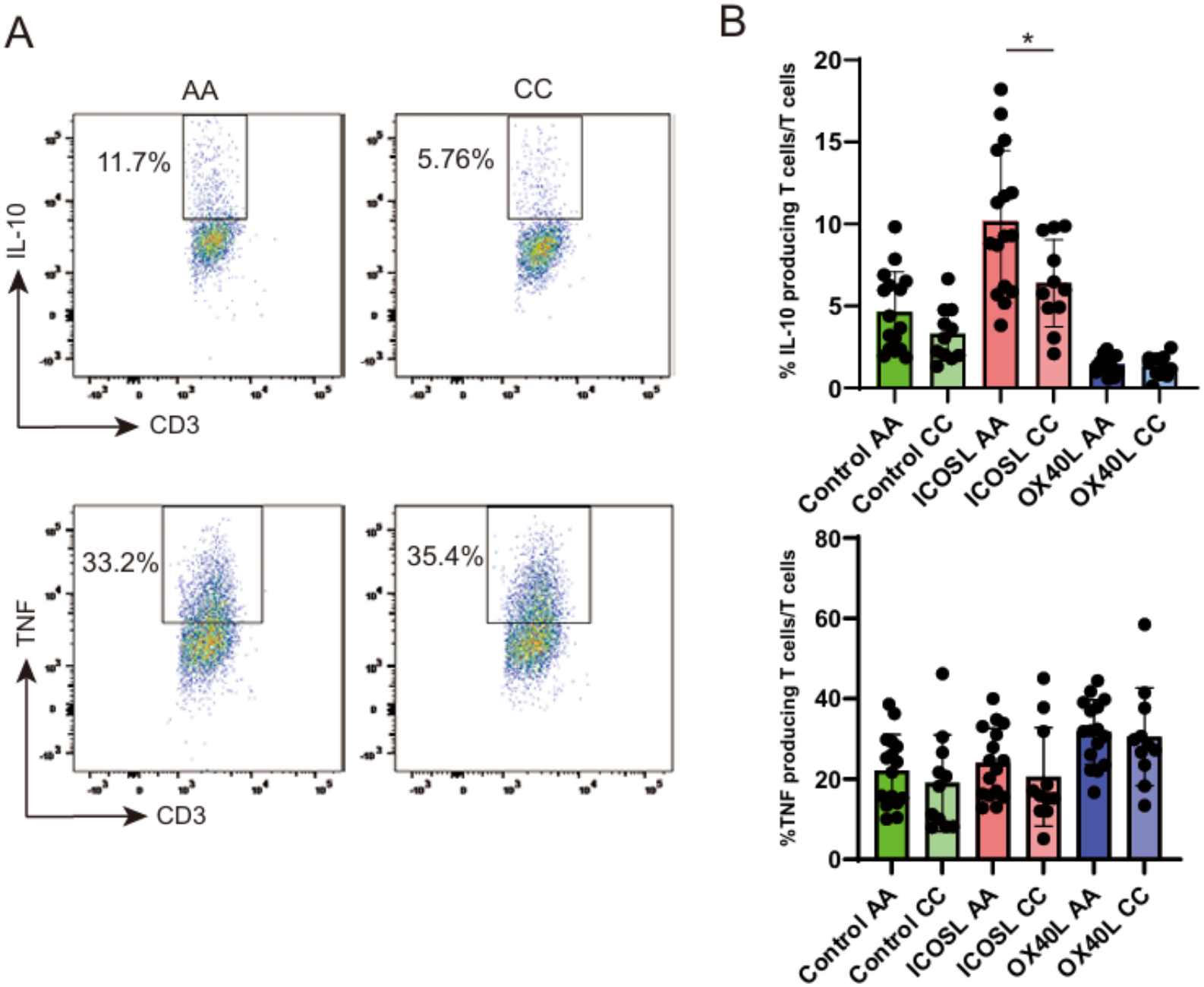
The rs117701653 risk variant augments ICOSL-mediated IL-10 responses in memory CD4⁺ T cells. **A.** Representative flow cytometry plots showing intracellular IL-10 (upper panels) and TNF (lower panels) production by blood memory CD4⁺ T cells from control donors carrying the rs117701653 AA or CC genotype following stimulation with ICOSL^+^L cells. **B.** Summary data showing IL-10 (upper panel) and TNF (lower panel) production in memory CD4⁺ T cells from rs117701653 AA (n = 16) and CC (n = 11) genotype carriers following stimulation with control, ICOSL^+^, or OX40L^+^ L cells. *=*P* < 0.05. Statistical comparisons between AA and CC genotype carriers were performed separately for each L cell stimulation condition (control, ICOSL, and OX40L) using the Wilcoxon rank-sum test.

### ICOS- and OX40-driven T cell programs differentially regulate B cell differentiation and antibody responses

Given the enrichment of ICOS ligand and OX40 ligand in the T–B interaction niche (Figure 2), we next investigated how ICOS- and OX40-driven T cell programs shape B cell responses. Considering that IL-10 can support plasmablast differentiation and that, alternatively, the generation of CD11c⁺CD21⁻ age-associated B cells (ABC) is promoted by cytokines such as IL-21 and IFN-γ (30,31), we hypothesized that ICOS- and OX40-driven T cell programs may differentially shape B cell differentiation. To evaluate the functional consequences of ICOS- and OX40-driven T cell programs on B cell responses, we next performed experiments culturing human memory B cells with conditioned media derived from ICOSL-, OX40L-, or control-stimulated CD4⁺ T cells in the presence of soluble CD40L for 7 days. Control-, ICOSL-, and OX40L-conditioned media all enhanced IgG production and plasmablast differentiation compared with soluble CD40L alone; however, ICOSL-conditioned media induced the most pronounced increase in both IgG secretion and CD27^hi^CD38^hi^ plasmablast formation (Figures 7A-C).

**Figure 7.**
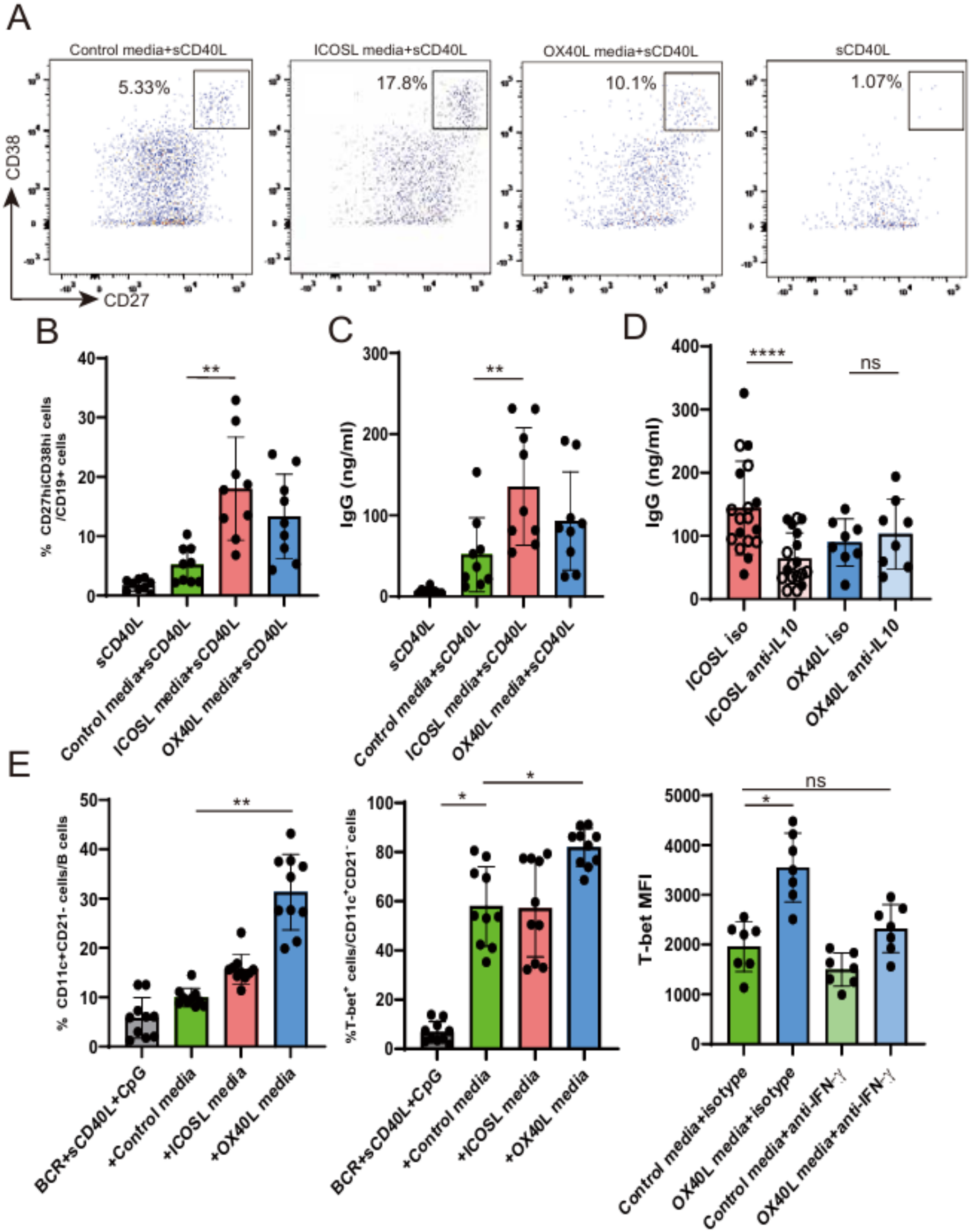
Distinct effects of ICOS- and OX40-driven T cell programs on B cell differentiation and antibody responses. **A.** Representative flow cytometry plots showing plasmablast differentiation of human memory B cells cultured with T cell-conditioned media generated from control-, ICOSL-, or OX40L-stimulated CD4⁺ T cells in the presence of soluble CD40L for 7 days. Plasmablasts were identified as CD19⁺CD27^hi^CD38^hi^ cells. **B.** Summary of the frequency of plasmablasts among total CD19^+^ cells (N=9). **C.** Measurement of IgG production in culture supernatants from memory B cells cultured with T cell-conditioned media by ELISA (N=9). **D.** Measurement of IgG production by ELISA in culture supernatants from memory B cells cultured as in (A-C), with the addition of anti-IL-10 neutralizing antibody or isotype control (ICOSL, N=18; OX40L, N=8). Filled circles indicate donors tested under both ICOSL and OX40L conditions (N=8), whereas open circles indicate additional donors tested under the ICOSL condition (N=10). **E.** Summary data showing the frequency of CD11c⁺CD21⁻ B cells and the proportion of T-bet⁺ cells within the CD11c⁺CD21⁻ B cell population (N=10). T-bet MFI in CD11c⁺CD21⁻ B cells following treatment with either anti-IFN-γ neutralizing antibody or isotype control antibody is also shown (N=7). *=*P* < 0.05, **=*P* <0.01, ****=*P* <0.0001, NS=not significant. Statistical significance was determined using the Friedman test followed by Dunn’s multiple comparisons test for (B, C, E) and the two-tailed Wilcoxon matched-pairs signed-rank test for (D), performed separately for ICOSL and OX40L conditions.

To determine whether IL-10 contributes to the enhanced IgG production induced by ICOSL-conditioned media, we performed IL-10 neutralization experiments. IL-10 blockade significantly reduced IgG production induced by ICOSL-conditioned media, whereas no significant effect was observed with OX40L-conditioned media (Figure 7D). Because ABC-like phenotypes can be efficiently induced from naïve B cells in vitro (31), we used naïve B cells to assess T cell-mediated induction of ABC-associated phenotypes. In separate experiments, purified naïve B cells were cultured with anti-IgM, soluble CD40L, and CpG in the presence of T cell-conditioned media, and the expression of CD11c, CD21, and T-bet was assessed after culture. Among the conditions tested, OX40L-conditioned media most strongly promoted the generation of CD11c⁺CD21⁻ B cells and increased T-bet expression within this population, leading to a marked induction of CD11c⁺CD21⁻T-bet⁺ B cells (Figures 7E, Supplementary Figure 5A-C). To determine whether IFN-γ mediated the OX40L-conditioned medium-induced T-bet upregulation, naïve B cells were cultured with OX40L-conditioned medium in the presence of anti-IFN-γ neutralizing antibody or isotype control. IFN-γ blockade abrogated the increase in T-bet expression induced by OX40L-conditioned medium, resulting in T-bet expression levels comparable to those observed in control-conditioned medium-treated B cells, without altering the frequency of CD11c^+^CD21^-^ B cells (Figure 7E, Supplementary Figure 5D). Collectively, these results demonstrate that ICOS-driven T cell programs can preferentially support plasmablast differentiation and enhance antibody production through an IL-10-dependent mechanism, whereas OX40-driven programs can promote the emergence of T-bet^+^ ABC-like B cell states.

## Discussion

Our study reveals that signals through ICOS and OX40 can promote distinct pathogenic CD4^+^ T cell states in human RA synovium. Although both ICOS and OX40 have been implicated in T cell activation and autoimmune inflammation, our findings demonstrate that these two co-stimulatory pathways induce divergent functional programs in synovial CD4^+^ T cells (Figure 3, 4 and 7). ICOS signaling promoted an IL-10–associated T cell program, with ICOS signatures preferentially enriched in IL-10-expressing Tph cells, and functional studies linking this to enhanced plasmablast differentiation and IgG production. In contrast, OX40L stimulation induced a pro-inflammatory T cell program characterized by increased TNF and IFN-γ production, with OX40 signatures enriched in IFN-response^hi^ CD4^+^ T cells, and functional studies linking this to enhanced generation of ABC-like B cells. These findings suggest that ICOS- and OX40-driven CD4^+^ T cell programs may contribute to RA pathogenesis through distinct mechanisms of T–B interaction, with ICOS promoting antibody-producing humoral responses and OX40 driving inflammatory B cell programs within the RA synovium.

Previous studies have primarily characterized ICOS as a critical regulator of germinal center Tfh cell differentiation and antibody responses (32–34). In this study, we extend this paradigm by demonstrating that in T cells from RA joints, ICOS preferentially induces an IL-10-associated Tph cell program rather than a classical germinal center Tfh program. IL-10-producing B cell-helper T cells have been described in human tonsils and autoimmune diseases such as systemic lupus erythematosus (SLE), where they contribute to extrafollicular B cell activation and antibody production (35–37). Consistent with these reports, ICOS-associated transcriptional signatures were strongly enriched in the Tph pathway but showed limited association with canonical Tfh1 or Tfh2 pathways (Figure 4F), suggesting that ICOS preferentially marks a distinct Tph cell program in peripheral inflamed tissues. These findings identify ICOS as an important marker and functional regulator of IL-10-associated Tph responses in RA synovium and suggest that ICOS-mediated T–B interactions may contribute to pathogenic humoral responses beyond classical germinal center biology.

Our findings further identify the Akt–mTORC1 pathway as a critical mediator of ICOS-dependent IL-10 production in human memory CD4⁺ T cells. ICOS-mediated activation of PI3K–Akt–mTOR signaling has been characterized as a key mechanism regulating Tfh differentiation, metabolic reprogramming, and effector function (9). Our study extends this framework by demonstrating that this signaling axis contributes to ICOS-induced IL-10 production in human CD4⁺ T cells, providing a mechanistic link between ICOS signaling and the IL-10-associated T cell program observed in RA synovium. Notably, ICOS-driven T cell responses were sufficient to promote downstream humoral immune programs, including plasmablast differentiation and IgG production (Figure 7A-C), demonstrating that ICOS-dependent T cell activation can shape pathogenic B cell responses in RA. These findings suggest the possibility that ICOS–Akt– mTORC1 signaling represents an important pathway connecting co-stimulatory signaling with cytokine production and B cell helper functions.

Human genetic studies further support the biological relevance of the ICOS– Akt signaling axis. Previous studies identified rs117701653 as a functional RA risk variant within the CD28/CTLA4/ICOS locus that enhances ICOS expression and augments downstream Akt signaling following ICOSL stimulation (27–29).

Consistent with these observations, we found that memory CD4⁺ T cells from individuals carrying the risk allele exhibited enhanced ICOS-dependent IL-10 production, providing genetic and functional support for the ICOS–Akt–IL-10 pathway identified in the present study and further linking genetic susceptibility to dysregulated immune responses in RA.

In contrast to ICOS, OX40 signaling was associated with a distinct inflammatory transcriptional program, characterized by enhanced TNF and IFN-γ production and enrichment within IFN-response^hi^ CD4⁺ T cells. Previous studies have proposed that tissue-derived OX40L⁺ antigen-presenting cells sustain the inflammatory functions of OX40-expressing T cells in peripheral tissues (38–40). Notably, genetic deficiency of OX40 has been reported to have minimal effects on plasma cell formation and antibody responses, suggesting that OX40 signaling is not essential for antibody-producing B cell differentiation (40,41). Instead, OX40 deficiency results in impaired generation of CD4⁺ effector memory T cells and reduced IFN-γ production, highlighting a predominant role for OX40 in sustaining inflammatory effector T cell responses (40,41). Unlike ICOS-driven responses, which favored plasmablast differentiation and IgG production, OX40L-stimulated T cells promoted the emergence of CD11c⁺CD21⁻ ABC-like B cells, a population associated with chronic inflammation and autoimmune diseases (31,42,43). Given that OX40L expression is detected in multiple synovial cell populations, including B cells, fibroblasts, and T cells, in RA (Supplementary Figure 1B-D), our findings suggest that CD4⁺ T cells activated through OX40 signaling may contribute to RA pathogenesis by promoting ABC-like B cell differentiation through inflammatory T cell–B cell interactions.

Beyond their effects on B cell differentiation, the divergent cytokine programs induced by ICOS and OX40 signaling may also influence the broader synovial immune environment. IL-10 produced by ICOS-driven T cell responses may contribute to the regulation of synovial inflammation by limiting macrophage inflammatory cytokine production and modulating antigen-presenting cell function (44). In contrast, OX40-driven production of TNF and other inflammatory cytokines could promote activation of additional synovial cell populations, including macrophages and fibroblast-like synoviocytes, leading to enhanced production of inflammatory mediators, chemokines, and matrix-degrading enzymes (45,46). The potential roles of the downstream effects of these co-stimulators on myeloid and stromal responses in RA remain to be examined in detail.

Several limitations of this study should be considered. First, although the artificial APC system used here enabled controlled interrogation of ICOS and OX40 signaling, it represents a reductionist model that does not fully recapitulate the complex cellular interactions, spatial organization, and antigen presentation processes present in the RA synovial microenvironment.

Importantly, Fc-tagged plate-bound ICOSL and OX40L stimulation reproduced the differential induction of IL-10 and TNF observed in the L cell system, supporting the biological relevance of these pathways (Figure 3E). Second, our B cell differentiation assays were performed using T cell-conditioned media rather than direct T–B cell co-culture, and therefore the contribution of reciprocal interactions between T cells and B cells, including B cell-derived costimulatory ligands, remains to be fully defined. Because activated B cells upregulate multiple costimulatory molecules (47), isolating the individual contribution of ICOSL and OX40L in a physiological setting remains challenging. Third, the magnitude and functional outcome of co-stimulatory signaling may depend on the strength and duration of TCR stimulation and may therefore vary under more physiological conditions.

Despite these limitations, our findings identify ICOS and OX40 as key regulators of distinct pathogenic T cell–B cell circuits within the RA synovium. Collectively, our study demonstrates that co-stimulatory pathways do not simply amplify a common T cell activation program but instead shape divergent CD4⁺ T cell states associated with distinct downstream immune responses.

## Methods

### Sex as a biological variable

Both male and female participants were included in this study. Sex was not used as a biological variable in the experimental design because the study was not powered to assess sex-specific differences.

### Human subjects research

Synovial fluid samples were collected from patients with RA as discarded fluid from clinically indicated arthrocentesis. Seropositive RA cases (RF+ and/or anti-CCP+) fulfilled 2010 ACR/EULAR classification criteria. Blood was obtained from individuals without inflammatory diseases. Blood samples from genotyped volunteer donors within the Mass General Brigham Biobank were obtained through the Recruitment Core of the Joint Biology Consortium (JBC, www.jbcwebportal.org). A total of 27 subjects (16 A/A and 11 C/C genotypes at rs117701653) were included in the analysis of cytokine production by peripheral blood memory CD4^+^ T cells using intracellular staining. Mononuclear cells were isolated by density centrifugation using Ficoll-Paque Plus (GE healthcare) and cryopreserved in fetal bovine serum (FBS) + 10% DMSO. Cryopreserved samples were thawed in RPMI + 10% FBS for experiments.

### L cell culture and transduction

L cells expressing CD32, CD58 and CD80 were kindly provided by Professor Megan Levings. These cells were used as a reductionist artificial antigen-presenting cell system: CD32 enables Fc receptor–mediated immobilization of anti-CD3 antibodies to provide a defined T cell receptor stimulus, while CD58 and CD80 serve as representative co-stimulatory molecules to support T cell activation and approximate key aspects of physiological APC–T cell interactions. A total of 4 × 10⁵ L cells/well were plated into 12-well plates in 2 mL of complete DMEM (DMEM with 10% FBS and 1% penicillin/streptomycin). After confirming that the cells were fully adherent, lentiviral vectors encoding ICOSL or OX40L (GenScript) were added to generate the respective transduced L cells. Twenty-four hours post-transduction, puromycin (4 μg/mL; MedChemExpress) was added to maintain transduction. Once cells reached confluence, they were washed with PBS, detached using 1× trypsin at 37°C for 5 min, neutralized with complete DMEM, collected, counted, and replated into T25 flasks (Corning) with puromycin for further culture.

### L cell-T cell co-culture experiments

One day prior to co-culture, L cells were treated with mitomycin C (1.5 µg/mL) (Tocris Bioscience) to inhibit cell proliferation. On the day of the co-culture experiment, L cells were washed and CD32 on L cells was bound with SK7 (200 ng/mL, Thermo Fisher Scientific) at 37°C prior to the co-culture experiment. L cells were washed again and seeded at 8 × 10⁴ cells per well in 100 µL of complete RPMI consisting of RPMI-1640 medium (Gibco #21875034, Thermo Fisher Scientific), 10% FBS and 1% penicillin/streptomycin in flat-bottom 96-well plates. After a 1-hour incubation, sorted 2 × 10⁴ purified T cell subsets in synovial fluid from RA synovial fluid or isolated 8 × 10⁴ memory CD4⁺ T cells from blood, were added to each well. Culture supernatants were collected on day 3 and analyzed by ELISA. For experiments assessing the involvement of Akt–mTORC1 signaling, an Akt inhibitor, ipatasertib (MedChemExpress), or rapamycin (Sigma-Aldrich) was added at the indicated concentrations and for the indicated durations.

### Isolation and cell sorting of T and B cell subsets

CD4^+^ T cells and CD19^+^ B cells were isolated from mononuclear cells by negative selection with MojoSort Human CD4 Memory T Cell Isolation Kit and MojoSort Human Pan B Cell Isolation Kit (BioLegend). CD4⁺ T cells isolated using this kit were operationally defined as CD45RA⁻ memory T cells. To purify T cell subsets from memory CD4^+^ T cells in synovial fluids from patients with RA, CD45RA^-^CXCR5^-^PD-1^int^ CD4^+^ T cells and Tph (CD3^+^CD4^+^CD45RA^-^CXCR5^-^PD-1^hi^) cells (3) were sorted by flow cytometry. To purify B cell subsets, memory B cells (CD19⁺CD27⁺) and naive B cells (CD19⁺IgD⁺CD27⁻) were sorted by flow cytometry from total B cells isolated using the MojoSort Human Pan B Cell Isolation Kit.

### Plate-bound ligand stimulation of memory CD4⁺ T cells

Flat-bottom 96-well plates were coated overnight at 4°C with anti-CD3 antibody (SK7, 5 µg/mL) together with either human IgG1 Fc control protein (His Tag; ACROBiosystems), recombinant human ICOSL protein (B7-H2/ICOSLG Fc Tag; ACROBiosystems), or recombinant human OX40L protein (TNFSF4 active trimer His Tag; ACROBiosystems) (5 µg/mL each in PBS). Before use, plates were washed with PBS to remove unbound proteins. Purified human memory CD4⁺ T cells were seeded at 8 × 10⁴ cells per well in complete RPMI. Cells were cultured under the indicated conditions, and supernatants were collected at the indicated time points for downstream analyses.

### CRISPR-Cas9 delivery

CRISPR-Cas9 ribonucleoprotein complexes targeting RAPTOR were delivered into activated memory CD4⁺ T cells by electroporation. Single-guide RNAs (sgRNAs) targeting RAPTOR were purchased from Integrated DNA Technologies (IDT) and complexed with recombinant Cas9 protein (Macrolab; 40 μM stock) at a 1:2 molar ratio (Cas9:sgRNA) for up to 15 minutes at room temperature. An sgRNA targeting CD19 was used as a negative control. Memory CD4⁺ T cells were stimulated for 48 h with Dynabeads™ Human T-Activator CD3/CD28 (Thermo Fisher Scientific) at a beads-to-cell ratio of 1:5 in complete RPMI medium consisting of RPMI-1640 supplemented with 10% FBS and 1% penicillin/streptomycin. Cells were then harvested, detached from beads, pelleted, and resuspended at 0.5–1 × 10⁶ cells per 20 μL in a mixture of Lonza P3 Primary Cell Solution and Supplement buffer (#V4XP-3032, Lonza). Electroporation was performed in 16-well Nucleocuvette™ strips using pulse code EH115 (#AAF-1002X, Lonza).

Immediately after electroporation, 150 μL of pre-warmed RPMI-1640 medium with 10% FBS was added to each cuvette, and cells were incubated at 37 °C with 5% CO₂ for 1 h. Cells were subsequently transferred to 12-well plates containing RPMI-1640 medium with 10% FBS and CD3/CD28 T-activator beads at a beads-to-cell ratio of 1:5. Two days after electroporation, cells were split and fresh complete RPMI medium was added. On day 4 post-electroporation, cells were split again and beads were removed. Cells were used for downstream experiments on day 5 after electroporation.

### Enzyme-Linked Immunosorbent Assay (ELISA)

Supernatants collected from co-culture experiments of L cells and T cells were analyzed for cytokine production, including IL-2, TNF, IFN-γ, CXCL13, IL-10 and IL-21. Cytokine concentrations were quantified using Human DuoSet ELISA kits specific for each cytokine (R&D Systems) according to the manufacturer’s instructions. IgG concentrations in culture supernatants from B cell differentiation experiments were quantified using the Human IgG (Total) Uncoated ELISA Kit (Invitrogen) according to the manufacturer’s instructions.

### Flow cytometry staining

Cells were stained in PBS with Aqua fixable live/dead dye (Invitrogen) for 15 minutes at room temperature to detect live or dead cells. For surface staining, cells were stained in PBS with 1% BSA with the following antibodies for 20–30 minutes at 4°C with indicated dilution: anti-CD3 Alexa Flour 700 (OKT3) 1:100, anti-CD4 FITC (RPA-T4) 1:100, anti-CD11c PE (Bu15) 1:100, anti-CD19 BV421 (HIB19) 1:100, anti-CD21 APC (Bu32) 1:100, anti-CD27 APC (O323), anti-CD38 PE (HIT2), anti-CD134 (OX40) PE (ACT35) 1:100, anti-CD185 (CXCR5) BV605 (J252D4), anti-CD252 (OX40 L) BV421 (ik-1) 1:100 (BD Biosciences), anti-CD275 (ICOSL) APC (2D3) 1:100, anti-CD278 (ICOS) BV785 (C398.4A) 1:100, anti-CD279 (PD-1) PE (EH12.2H7) 1:100 and anti-IgD FITC (IA6-2) 1:100 (all other antibodies from BioLegend). Cells were washed in cold PBS plus 1% BSA. For intracellular staining, the eBioscience™ Foxp3 / Transcription Factor Staining Buffer Set (Thermo Fisher Scientific) was used. Cells were stained for viability and indicated surface markers as above. Following surface staining, cells were washed and incubated with 1xFixation/Permeabilization Buffer at room temperature for 30 minutes. Cells were then washed in 1x eBioscience Permeabilization Buffer and incubated with anti-IL-10 PE antibody (JES3-9D7) 1:100 and anti-TNF BV421 antibody (Mab11) 1:100 in the presence of Human TruStain FcX™ for 30min at room temperature (all from BioLegend). Cells were then washed in 1x eBioscience Permeabilization Buffer. Data acquired on a BD Fortessa analyzer using FACSDiva software and were analyzed using FlowJo.

### Single cell RNA-seq of cells from patients with RA

Single-cell RNA-seq data were analyzed using Seurat with standard workflows for normalization, dimensionality reduction, and clustering. The single cell RNA-seq dataset from patients with RA was generated though the Accelerating Medicines Partnership (AMP) (10). T cells were identified as described (10). To analyze ICOSL and OX40L expression across cell populations, 314,011 log-normalized cells were downsampled to 50,000. A Seurat object was generated, and highly variable features were identified using the “vst” method. Data were scaled and subjected to PCA using the top 2,000 variable features. The first 30 PCs were used for UMAP, neighbor graph construction, and clustering (resolution 0.5). UMAP plots were generated to visualize cell clusters (Figure 1D, 1E; Supplementary Figure 1). For Figure 1E, ligand expression was smoothed by averaging across each cell’s 30 nearest neighbors in UMAP space.

### B cell differentiation experiments

Sorted naive B cells were cultured in T cell-conditioned medium in the presence of anti-human IgM stimulation antibody (10 µg/mL; Jackson ImmunoResearch), soluble CD40L (100 ng/mL; BioLegend), and a TLR9 agonist (ODN2006, 1 µM; InvivoGen) for 5 days. For IFN-γ blockade experiments, cultures were supplemented with either anti-human IFN-γ neutralizing antibody (3 µg/mL; BioLegend) or isotype control antibody (3 µg/mL; Invitrogen). ABC differentiation was assessed by flow cytometry based on the frequency of CD11c⁺CD21⁻ B cells. T-bet expression in CD11c⁺CD21⁻ B cells was also evaluated. For plasmablast differentiation experiments, sorted memory B cells were cultured in T cell-conditioned medium in the presence of soluble CD40L (1 µg/ml) for 7 days. Plasmablast differentiation was assessed by flow cytometry as the proportion of CD19⁺CD27^hi^CD38^hi^ cells, and IgG levels in the culture supernatants were measured by ELISA. For IL-10 blockade experiments, cultures were supplemented with either anti-human IL-10 neutralizing antibody (1 µg/mL; R&D Systems) or the corresponding isotype control antibody (1 µg/mL; R&D Systems).

### Bulk RNA-seq and transcriptomic signature analysis

Tph cells or PD-1^int^CXCR5^-^CD4^+^ T cells in synovial fluids from RA patients were co-cultured with L cells for 24 hours. After co-culture, cells were stained with viability dye and surface antibodies described as in **Flow cytometry staining**, and live CD3^+^ T cells were sorted by flow cytometry directly into tubes containing Buffer TCL (QIAGEN). Low input bulk RNA-Seq libraries were prepared at Broad Technology Labs at the Broad Institute of Harvard and MIT using the Illumina SmartSeq2 platform. Libraries were Sequenced to generate 38 base paired-end reads. FASTQ files from sequencing were examined with FastQC for quality control and trimmed with trimmomatic. Reads were aligned to human genome hg38 (GRCh38) using hisat2 alignment program. Differentially expressed genes (DEGs) were identified using DESeq2 with an adjusted p-value threshold of < 0.1. Principal component analysis (PCA) was performed using the prcomp function in R using all genes after variance-stabilizing transformation and batch effect correction. ICOSL- and OX40L-associated gene signatures were derived from genes differentially expressed between ICOSL- and OX40L-stimulated T cells. Signature module scores were calculated using the AddModuleScore function in Seurat and applied to the RA synovial single-cell RNA-seq dataset to assess the distribution of ICOSL- and OX40L-associated transcriptional programs across CD4⁺ T cell subsets.

### Gene set enrichment analysis

Gene set enrichment analysis (GSEA) was performed using the fgsea package in R. Previously published T cell state–associated gene sets defined by the T-CellAnnoTator (TCAT) framework were used as reference gene sets (22). Variance-stabilized expression values generated by DESeq2 were used to calculate gene-wise statistics between ICOSL- and OX40L-stimulated conditions. Differential ranking of genes was performed using the moderated t-statistics obtained from the limma package, and ranked gene lists were used as input for fgsea analysis. Gene sets were evaluated using 10,000 permutations, with pathway significance determined based on normalized enrichment scores (NES) and adjusted p-values, with an adjusted p-value < 0.01 considered statistically significant.

### Western blot

To assess knock out of CRISPR targets, 10^5^ CRISPR targeted cells were lysed directly in LDS loading buffer (Thermo Fisher Scientific) with 5%, 2-mercaptoethanol (Sigma Aldrich). DNA was treated with the addition of 25U of universal nuclease (Thermo Fisher Scientific) to samples before incubating for 20 minutes at room temperature with intermittent vortexing. Samples were then boiled at 70 degrees Celsius for 10 minutes before being loaded for analysis on a 4-12% Bis-Tris Gel (Thermo Fisher Scientific). Proteins were separated and transferred using standard western blotting techniques. Membranes were blocked in 5% non-fat milk powder in Tris buffered saline with 0.1% tween (TBST). Monoclonal antibodies against target proteins were incubated overnight in 5% BSA-TBST; anti-RAPTOR and anti-Cyclophilin B were both purchased from Cell Signaling Technology. Blots were developed using anti-Rabbit-HRP (Cell Signaling Technology) in combination with West Femto Substrate (Thermo Fisher Scientific). Blots were then visualized using the ChemiDoc Imaging System and ImageLab Software (both Bio-Rad).

### Spatial transcriptomic analysis

Previously published spatial transcriptomic data from RA synovial tissue that were generated using the Xenium 5k gene panel (10X) were reanalyzed (20, 21). Data of 17 patients were analyzed, using both pre- and posttreatment samples as previously detailed (20, 21). In brief, the analysis was performed using Seurat (v5.1.0) (48). Spatial niches were defined using the tessera package (49). Niche-level gene expression was analyzed by normalization, detection of variable features, scaling, and principal component analysis with Seurat default settings. Data integration was performed using harmony (v1.2.4) (50), a shared nearest neighbor graph constructed based on the harmony results, from which Louvain-based clustering was performed and niche types were identified by expression of marker genes and topographical location.

### Statistics

Numerical data in the in vitro experiments were presented as mean of the different experiments and standard error of the mean (SEM). Comparisons between two paired groups were performed using the non-parametric Wilcoxon signed-rank test. For analyses involving more than two paired groups, the non-parametric Friedman test followed by Dunn’s multiple comparisons test was used. For cytokine analyses of RA synovial Tph and PD-1^int^CXCR5^-^CD4⁺ T cells, cytokine values were log-transformed before analysis because the raw data were not normally distributed. Normality of the log-transformed data was confirmed by Q–Q plots and the Shapiro–Wilk test, and statistical analyses were performed on the log-transformed data using linear mixed-effects models (lme4 package in R), with experimental condition as a fixed effect and donor as a random effect. Pairwise comparisons versus the control condition were performed using Dunnett-adjusted estimated marginal means (emmeans package). Differences in gene signature module scores across T cell clusters were assessed using the Kruskal–Wallis test followed by pairwise Wilcoxon rank-sum tests with Benjamini–Hochberg correction for multiple comparisons. Correlations between gene signature module scores, cytokine expression, and T cell subset frequencies were assessed using Spearman’s rank correlation analysis in R. For all tests, *P* values less than 0.05 were considered significant. All analyses were performed using GraphPad Prism 11 (Prism) or R, as appropriate.

### Study approval

Human subjects research was performed according to the Institutional Review Board at Mass General Brigham (IRB protocol 2014P002558, 2020P000119, and 2020P003750) via approved protocols with informed consent, according to the Declaration of Helsinki.

## Data availability

The datasets generated during and/or analyzed during the current study are available from the corresponding author on reasonable request. The results published here are in part based on data obtained from the ARK Portal (http://arkportal.synapse.org).The Accelerating Medicines Partnership (AMP) RA/SLE Network data used for this publication are available at syn52297840. Previously published RA spatial transcriptomics data (20) are available on Zenodo https://doi.org/10.5281/zenodo.15058262 and https://doi.org/10.5281/zenodo.15058715.

## Acknowledgments

We thank the Accelerating Medicines Partnership: RA/SLE Network for generation of the rheumatoid arthritis synovial scRNA-seq data. Data from the AMP RA/SLE Network were obtained from the ARK Portal (arkportal.synapse.org). We thank Megan Levings (University of British Columbia, Vancouver, Canada) for providing the L cells.

## Author Contributions

K.H. conceived the project, performed experiments, analyzed data and wrote the manuscript. J.S. established the L cell co-culture system and contributed to bulk RNA-seq analysis and in vitro experiments. L.O. performed spatial transcriptomic analysis of rheumatoid arthritis synovial tissue and generated the corresponding figures. K.E.M. assisted with in vitro experiments. T.S. assisted with computational analysis. A.H.J., E.M.M. and M.W. contributed to patient recruitment. H.L.R. processed patient samples and performed cell isolation. T.K. and P.A.N. contributed to the collection of genotype-stratified patient samples. S.T.G.O. and K.S.W. generated the spatial transcriptomic data and contributed to data analysis. B.J., L.-Y.H. and N.R. contributed to data interpretation. D.A.R. conceived the project, supervised the work and wrote the manuscript. All authors discussed the results and revised the manuscript.

