## Supplemental Figures for "Distinct ICOS- and OX40-driven CD4⁺ T Cell Programs Shape Divergent B Cell Responses in Rheumatoid Arthritis"

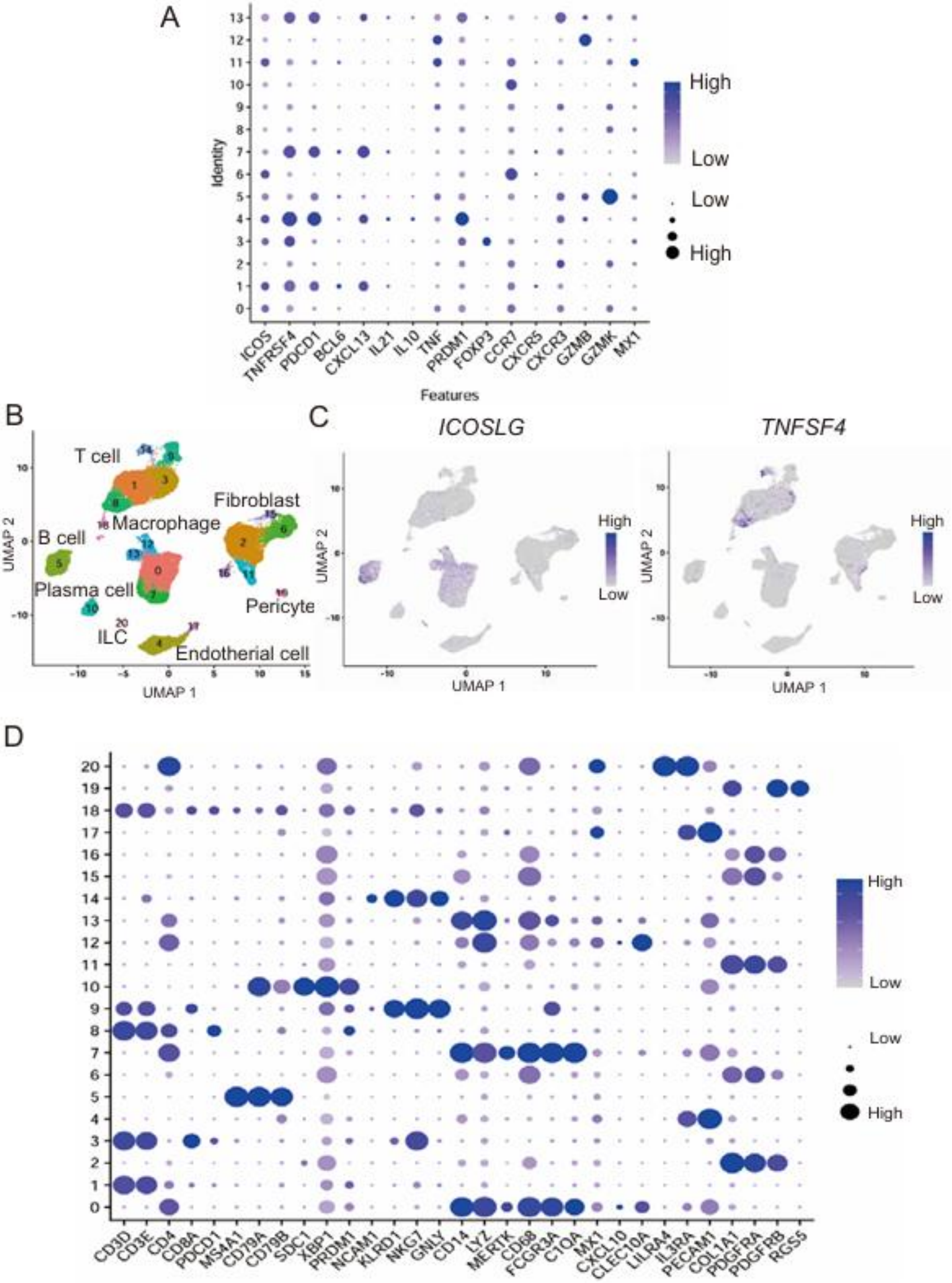


A
Identity
13
12
11
10
9
8
7
6
5
4
3
2
1
0
ICOS
TNFRSF4
PDCD1
BCL6
CXCL13
IL21
IL10
TNF
PRDM1
FOXP3
CCR7
CXCR5
CXCR3
GZMB
GZMK
MX1
Features
High
Low
Low
High
B
T cell
B cell
Macrophage
Fibroblast
Plasma cell
Pericyte
ILC
Endotherial cell
14
9
1
3
8
18
12
13
0
7
5
10
20
4
17
15
6
2
16
11
19
UMAP 2
10
0
−10
UMAP 1
−10
−5
0
5
10
15
C
ICOSLG
UMAP 2
10
0
−10
UMAP 1
−10
0
10
High
Low
TNFSF4
UMAP 2
10
0
−10
UMAP 1
−10
0
10
High
Low
D
20
19
18
17
16
15
14
13
12
11
10
9
8
7
6
5
4
3
2
1
0
CD3D
CD3E
CD4
CD8A
PDCD1
MS4A1
CD79A
CD79B
SDC1
XBP1
PRDM1
NCAM1
KLRD1
NKG7
GNLY
CD14
LYZ
MERTK
CD68
FCGR3A
C1QA
MX1
CXCL10
CLEC10A
LILRA4
IL3RA
PECAM1
COL1A1
PDGFRA
PDGFRB
RGS5
High
Low
Low
High

**Supplementary Figure 1.** Gene expression of the clusters in the scRNA-seq data from RA patients. **A.** Gene expression of the $CD4^+$ T cell clusters in the scRNA-seq data in **Figure 1A. B.** UMAP clustering of total cells in synovial tissue scRNA-seq from patients with RA. **C.** Expression of *ICOSLG* (encoding ICOSL) and *TNFSF4* (encoding OX40L) in total cell clusters. **D.** Gene expression of the $CD4^+$ T cell clusters in the scRNA-seq data in **Supplementary Figure 1B.**

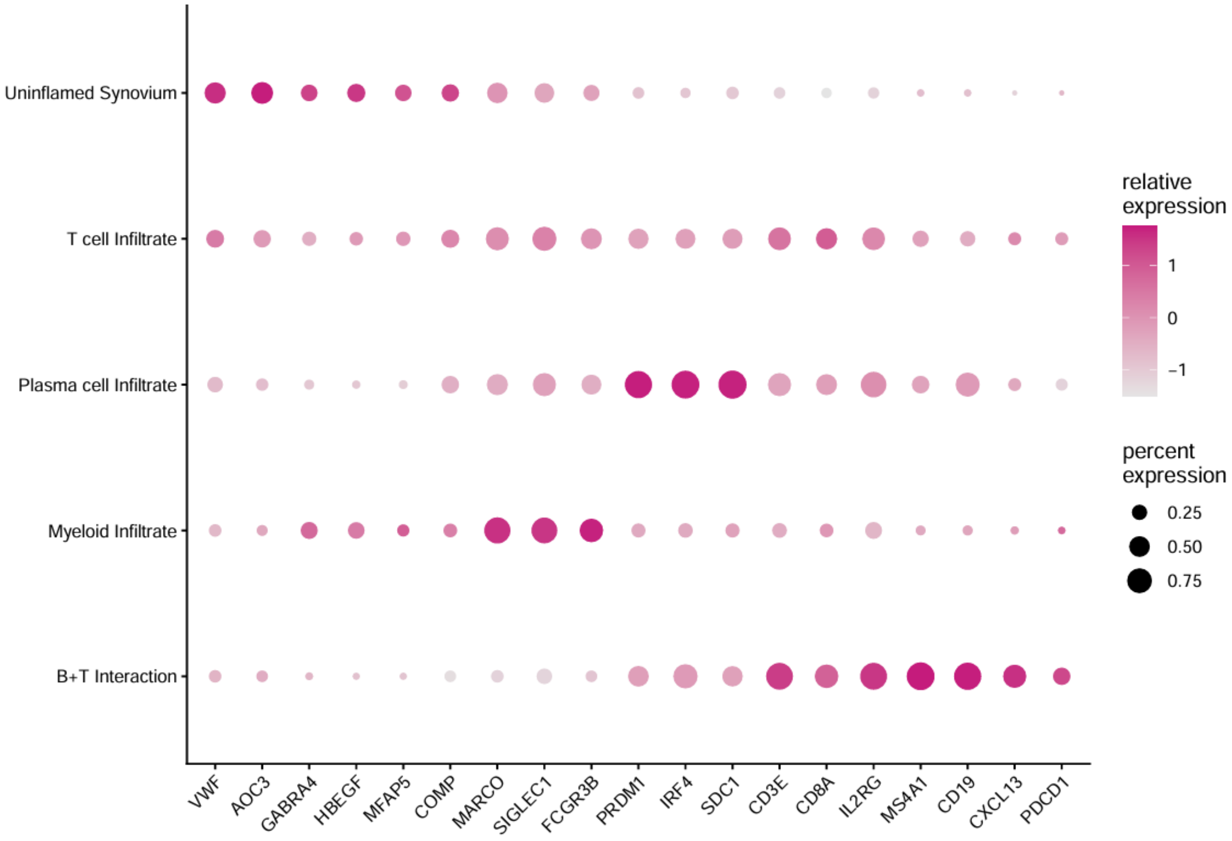


**Supplementary Figure 2.** Gene expression in niches with differing patterns of immune infiltrates identified by spatial transcriptomics of RA synovium.

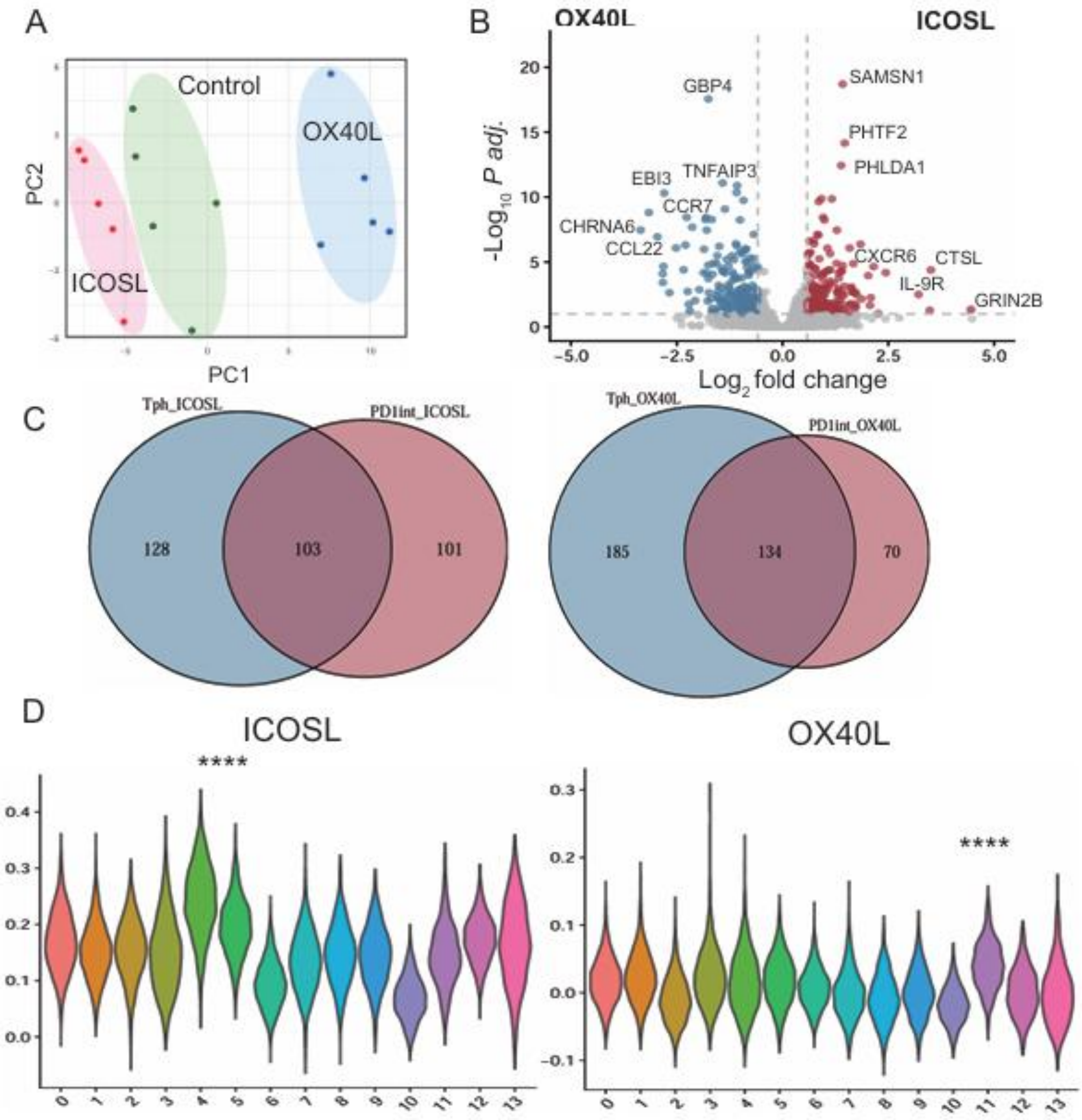



**Supplementary Figure 3.** Transcriptional responses to ICOSL and OX40L are conserved in PD-$1^{int}$CXCR$5^-$ synovial CD$4^+$ T cells. **A**. PCA of bulk RNA-seq data from sorted RA synovial PD-$1^{int}$CXCR$5^-$ CD$4^+$ T cells stimulated with control, ICOSL$^+$, or OX40L$^+$ L cells. **B.** Volcano plot showing differentially expressed genes (DEGs) induced by ICOSL versus OX40L stimulation in PD-$1^{int}$CXCR$5^-$CD$4^+$ T cells. **C.** Overlap of DEGs identified in Tph cells and PD-$1^{int}$CXCR$5^-$CD$4^+$ T cells following ICOSL or OX40L stimulation. **D.** Module scores of ICOS- and OX40-induced gene signatures generated from DEGs identified in $PD\text{-}1^{int}CXCR5^{-}CD4^{+}$ T cells were calculated and compared across RA synovial $CD4^{+}$ T cell subsets using the synovial scRNA-seq dataset (10). Statistical significance was determined using the Kruskal–Wallis test followed by pairwise Wilcoxon rank-sum tests with Benjamini–Hochberg correction. ****$P<0.0001$.

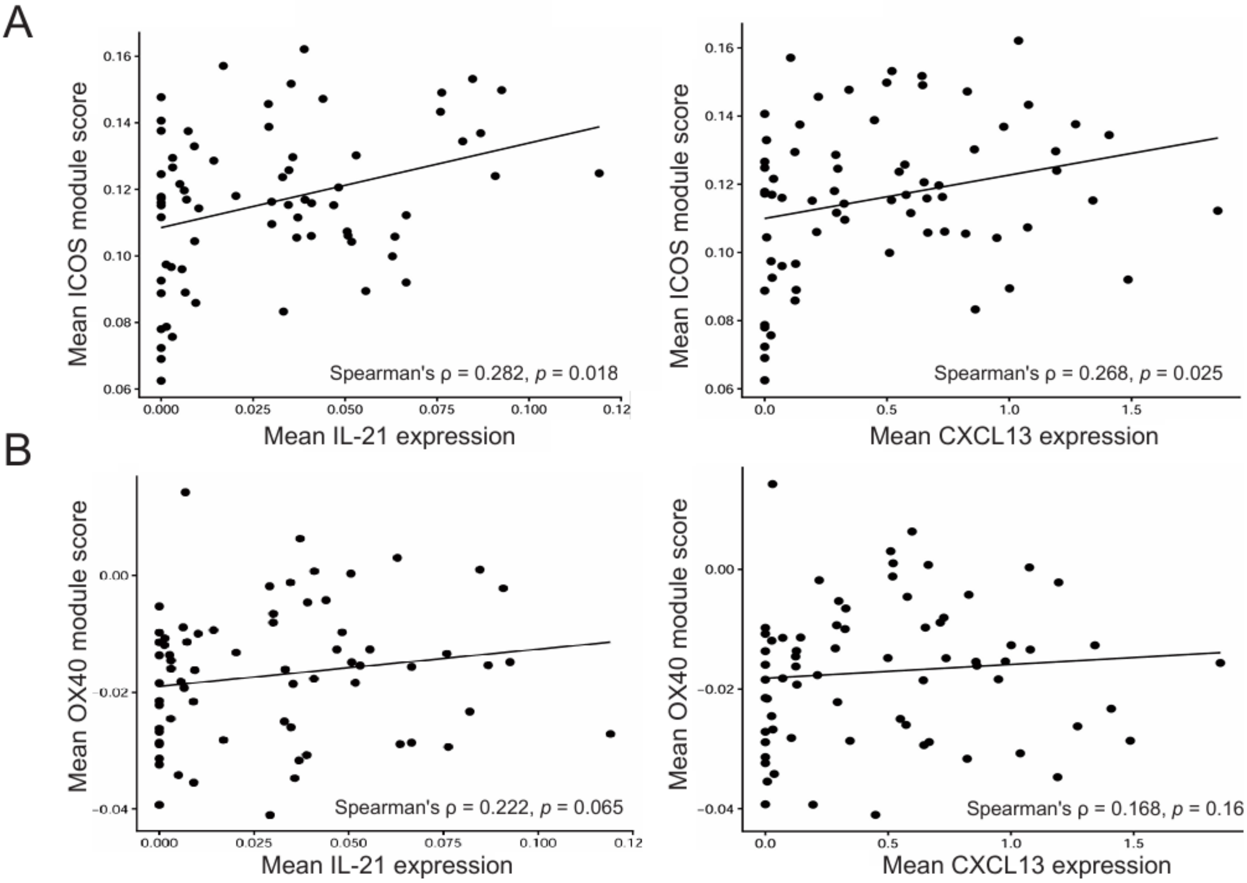



**Supplementary Figure 4.** ICOS-, but not OX40-associated transcriptional programs correlate with Tph-related cytokine expression in RA synovial $CD4^{+}$ T cells. **A.** Correlation analysis between the ICOS module score and IL-21 or CXCL13 expression across individual RA synovial $CD4^{+}$ T cell samples. The ICOS module score was generated from DEGs upregulated in ICOSL-stimulated relative to OX40L-stimulated RA synovial Tph cells. **B.** Correlation analysis between the OX40 module score and IL-21 or CXCL13 expression across individual RA synovial $CD4^+$ T cell samples. The OX40 module score was generated from DEGs upregulated in OX40L-stimulated relative to ICOSL-stimulated RA synovial fluid Tph cells. Spearman correlation coefficients ($\rho$) and *P* values are shown.

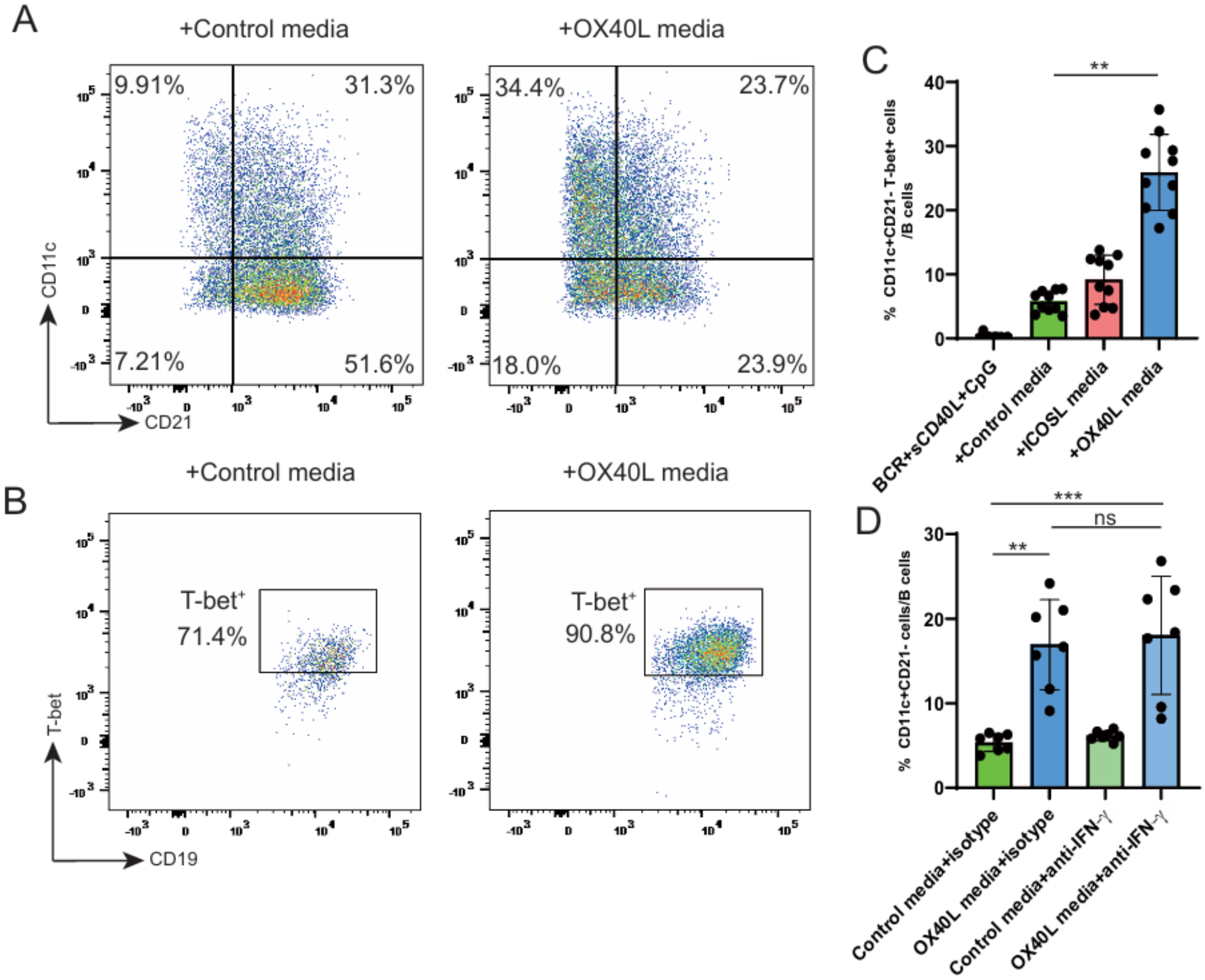



**Supplementary Figure 5.** OX40L-conditioned media promote the generation of $CD11c^+CD21^-T\text{-}bet^+$ B cells. **A.** Representative flow plots of $CD11c^+CD21^-$ B cells after 5 days of culture of naive B cells with control or OX40L-conditioned media in the presence of anti-IgM, soluble CD40L, and CpG. **B.** Representative flow cytometry plots of T-bet expression in $CD11c^+CD21^-$ B cells under the same culture conditions. **C.** Summary data showing the frequency of $CD11c^+CD21^-T\text{-}bet^+$ B cells (N=10). **D.** Summary data of the proportion of $CD11c^+CD21^-$ B cells following treatment with either anti-IFN-$\gamma$ neutralizing antibody or isotype control antibody is also shown (N=7). **=$P$ <0.01, ***=$P$ <0.001, NS=not significant. Friedman test followed by Dunn’s multiple comparisons test.
